# fMRS World Model

**DOI:** 10.64898/2026.12.08.772357

**Authors:** Tian Lyu, Saad Jbabdi, Zhengyang Sun, Simon M. Finney, William T. Clarke

## Abstract

Functional magnetic resonance spectroscopy (fMRS) measures task-evoked metabolite dynamics, but low signal-to-noise ratio and the lack of a canonical metabolite response function (MRF) increase the response estimation dependence on stimulation design. Invariant, evenly spaced periodic task blocks repeatedly sample the same transition history and may obscure history-dependent responses. We break this circularity by framing fMRS stimulation design as a model-based planning problem. Given an observed first session, a stimulation-conditioned world model predicts metabolic trajectories under candidate second-session designs, a reward ensemble estimates MRF recovery error, and the cross-entropy method optimises the sequence. Across even-block designs with different durations, randomised designs, and the proposed optimised designs, predicted and true glutamate MRF-error reductions correlated strongly (Spearman *ρ* = 0.95). In 64 held-out simulated subjects, the optimised designs increased mean MRF Kling–Gupta efficiency by 10% (0.334 to 0.368). Retrospective analysis of 13 participants supported cross-cohort reproducibility. These results introduce model-based planning as a data-driven approach to fMRS stimulation design that can be tailored to population-specific dynamics, such as disease-altered responses, with potential extension to other functional neuroimaging modalities.

Code is available at https://github.com/JasonLvernex/fMRS-WorldModel.

## 1. Introduction

Functional magnetic resonance spectroscopy (fMRS) measures task-evoked metabolite dynamics and is an extreme case of recovering a nonlinear system’s response from noisy observations: the low signal-to-noise ratio (SNR) and fitting uncertainty of time-resolved spectra make these dynamics difficult to estimate (Stanley and Raz, 2018; Ip et al., 2017). Unlike task fMRI, where a canonical haemodynamic response function (HRF) serves as the regressor for individual- and group-level analyses (Glover, 1999; Lindquist et al., 2009), fMRS has no established metabolite response function (MRF): even glutamate (Glu) responses range from rapid transients to slower block-wise changes (Mullins, 2018; Koolschijn et al., 2023). Without a known MRF, the response shape has to be estimated together with the spectral fit. A known MRF could instead be used as a fixed regressor in dynamic fitting (Clarke et al., 2024), as the HRF is in fMRI, letting fMRS reuse HRF-based analysis tools. How accurately an MRF is captured depends, in turn, on the stimulation sequence.

Most fMRS paradigms use periodic stimulation and rest blocks fixed before the underlying response is known. These designs provide strong condition contrast but repeatedly sample the same transition history. In fMRI, randomised and jittered designs can estimate responses more efficiently than conventional blocks (Burock et al., 1998; Dale, 1999; Liu et al., 2001; Liu and Frank, 2004). This limitation is amplified in fMRS because habituation, recovery, and saturation make the metabolic response nonlinear and dependent on preceding stimulation (Apšvalka et al., 2015). Consequently, the same MRF may be substantially easier to recover under one sequence than another: in Figure 1, an uneven sequence reveals a transient response that the even-block design obscures at the same duration and noise level. Selecting an informative sequence is therefore circular: the optimal design depends on unknown response dynamics, while those dynamics are difficult to estimate from a conventional design.

**Figure 1:**
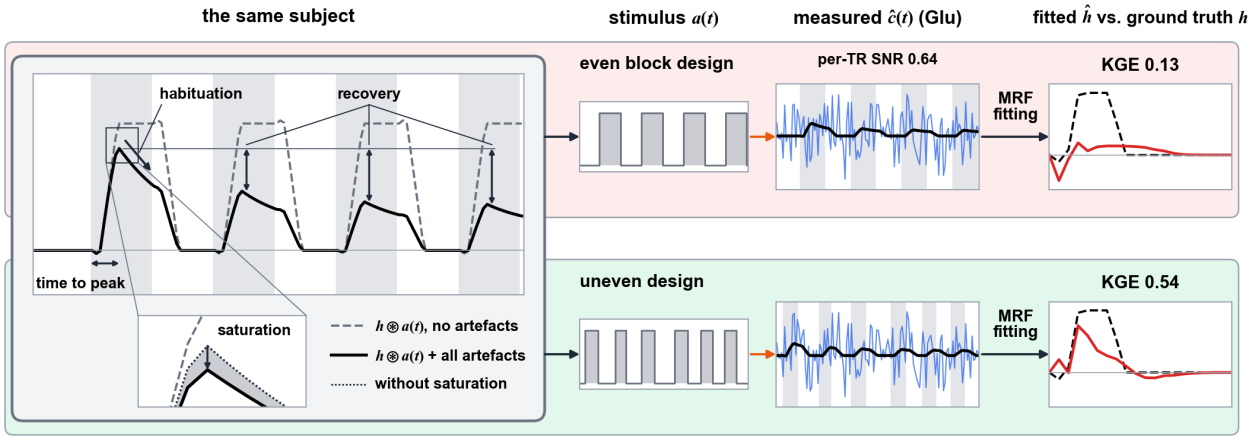
Why stimulation design matters. The same MRF can be poorly or accurately recovered under different stimulus sequences when the measured response exhibits habituation, recovery, and saturation.

We break this circularity by framing fMRS stimulation design as a model-based planning problem: the stimulus is an action, the fitted metabolite trajectory is an observation, and MRF recovery error is the planning cost. Given an observed first session, a stimulation-conditioned world model predicts metabolic trajectories under candidate second-session designs, an MRF-oriented reward model estimates their recovery error, and the cross-entropy method (CEM) selects the lowest-error sequence. This transfers learned-dynamics planning (Chua et al., 2018; Hafner et al., 2019) to fMRS, where scoring each candidate design would otherwise require simulating and fitting its spectra under many noise draws.

The design is optimised online, between the two sessions of one visit. Because the world model conditions on the observed first-session stimulation and metabolite trajectory and is trained on broadly varied simulated dynamics, it can tailor the design to population-specific dynamics that a single linear response model cannot distinguish, such as the absent or exaggerated visual-stimulation-evoked lactate responses reported in mitochondrial encephalomyopathy and panic disorder (Kuwabara et al., 1994; Maddock et al., 2013).

Our contributions are: (1) the first stimulation-conditioned world-model framework for online fMRS stimulation design; (2) a planning architecture integrating uncertainty-aware spectral fitting, latent metabolic dynamics, MRF-oriented reward learning, and CEM; (3) simulation evidence that the learned reward preserves candidate ranking (*ρ* = 0.95) and improves mean Glu MRF Kling–Gupta efficiency (KGE) by 10%, with retrospective evaluation on 13 participants; and (4) a modular formulation extensible to fMRI.

## 2. Related Work

### Dynamic fMRS and neuroimaging experimental design

Block fMRS has been used to detect task-related metabolite changes, including simultaneous Glu and BOLD responses (Ip et al., 2017). However, stimulation schedules remain empirically chosen, typically as block or jittered event-related designs (Koolschijn et al., 2023), without an explicit criterion for identifying the sequence most informative for MRF recovery.

fMRI experimental-design studies have examined trade-offs among detection power, response-estimation efficiency, predictability, and entropy (Burock et al., 1998; Dale, 1999; Liu et al., 2001; Liu and Frank, 2004). Bayesian optimisation has also selected stimuli that evoke a target real-time fMRI state (Lorenz et al., 2016). In contrast, we optimise a complete fMRS sequence for MRF recovery using a learned history-dependent model.

### Predictive brain models and model-based planning

Joint-embedding predictive architectures learn representations by predicting latent targets (Assran et al., 2023). Brain-JEPA applies this principle to masked fMRI dynamics, but evaluates the learned representations through demographic, disease, and trait prediction rather than using action-conditioned rollouts for experimental planning (Dong et al., 2024). LeWorldModel extends joint-embedding prediction to stimulation-conditioned visual dynamics and provides the architectural basis for our predictor (Maes et al., 2026).

In model-based reinforcement learning for simulated robotic control, PETS and PlaNet learn the dynamics of the environment from experience and plan by evaluating candidate action sequences through this learned model (Chua et al., 2018; Hafner et al., 2019); CEM refines the candidates by repeatedly refitting their distribution to the best-scoring (elite) set (Rubinstein, 1999). We combine this planning principle with stimulation-conditioned latent prediction: the world model imagines metabolic trajectories, the reward model evaluates MRF recoverability instead of task return, and CEM optimises the stimulation sequence.

## 3. Method

### 3.1. Problem Formulation and Overview

Given the fitted trajectory from an acquired first session, we aim to select a stimulation design for a second session that improves recovery of the MRF **h** (Figure 2). Let **a**_1_, **a**_2_ ∈ {0, 1}^*T*^ denote the observed and candidate stimulation sequences, where *T* = 128 is the number of repetition times (TRs) in each session, with one complex free induction decay (FID) acquired every TR = 4 s. At TR *t*, the corresponding complex FIDs are **S**_1,*t*_, **S**_2,*t*_ ∈ ℂ^*F*^, where *F* = 2046 is the number of complex FID samples per acquisition. Spectral fitting yields concentrations 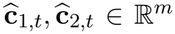 and uncertainties 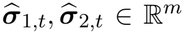. The target MRF is **h** ∈ ℝ^*m×L*^, with *m* = 19 metabolites and *L* = 20 is the temporal length of each metabolite-specific MRF convolution kernel.

**Figure 2:**
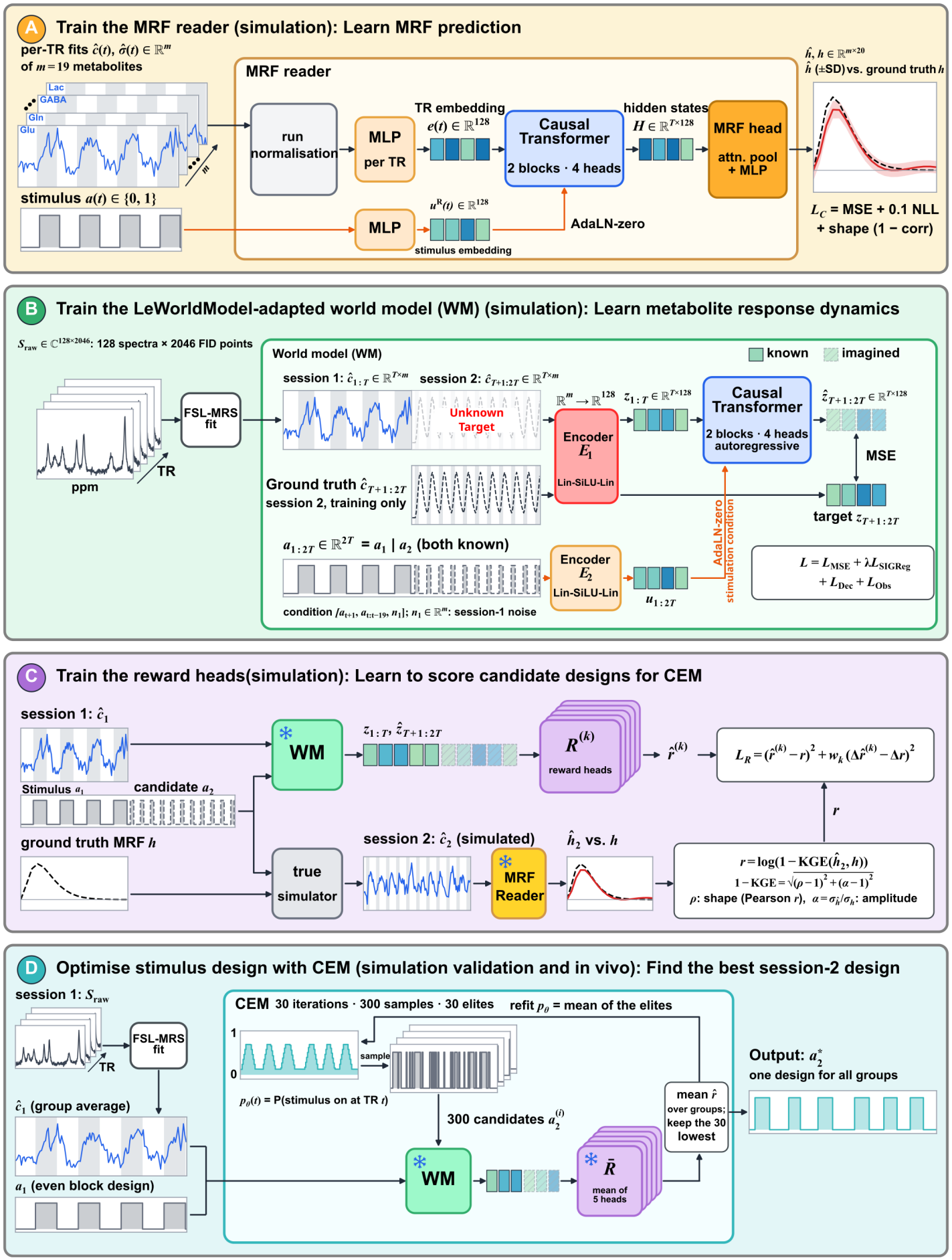
Framework overview: **(A)** MRF reader, **(B)** stimulation-conditioned latent world model, **(C)** reward ensemble, and **(D)** CEM design optimisation.

### 3.2. Metabolic Simulation with Habituation, Recovery, and Saturation

We designed a simulator that generates subject-specific MRFs and paired metabolite trajectories for model training and controlled evaluation. Beyond the standard linear response (**h**_*j*_ ∗ *a*)(*t*), it models habituation, recovery, and saturation. For metabolite *j*, the response sensitivity *g*_*j*_(*t*) ∈ [0, 1] follows 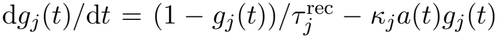, where 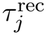 controls recovery during rest and *κ*_*j*_ controls attenuation during stimulation. Here, *g*_*j*_(*t*) = 1 denotes the fully recovered state, whereas smaller values attenuate the effective stimulus *d*_*j*_(*t*) = *a*(*t*)*g*_*j*_(*t*). The response is then computed as *x*_*j*_(*t*) = (**h**_*j*_ ∗ *d*_*j*_)(*t*) and bounded by saturation as 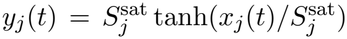, giving 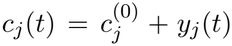. Consequently, block duration and rest history affect the trajectory even when total stimulation time is unchanged. The sampled MRFs include slow and onset-transient responses. Their construction and the full simulator are detailed in Appendix B and Figures S1 and S2.

### 3.3. Spectral Observation and Dynamic Fitting

At each time point, the simulator combines the metabolite concentrations with basis spectra and spectroscopic nuisance parameters, and adds complex measurement noise. Let *r* ∈ {1, 2} index the session and **S**_*r,t*_ denote the simulated spectrum at TR *t*.

Spectra are fitted using FSL-MRS (Clarke et al., 2021). Following the dynamic-fitting formulation of Clarke et al. (2024), spectroscopic nuisance parameters are shared across the run, whereas metabolite concentrations are allowed to vary at each time point. The fit returns metabolite concentrations 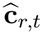 and their estimated uncertainties 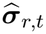.

This stage exposes the MRF reader to the concentration bias and heteroscedastic uncertainty produced by fitting low-SNR fMRS spectra.

### 3.4. MRF Reader

The MRF reader estimates the MRF from noisy concentration trajectories and their fitting uncertainties. At each time point, its input concatenates run-normalised log concentrations and relative log uncertainties:

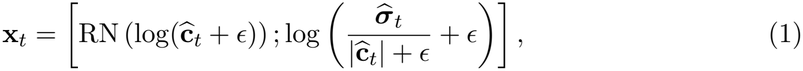

where RN denotes metabolite-wise normalisation within a run and *ϵ* is a small constant for numerical stability. As shown in Figure 2A, a per-TR multilayer perceptron (MLP) produces the TR embedding **e**(*t*) ∈ ℝ^128^, while a second MLP maps the binary stimulus *a*(*t*) to the stimulus embedding **u**^R^(*t*) ∈ ℝ^128^. A two-block, four-head causal Transformer produces the hidden states **H** ∈ ℝ^*T ×*128^ (Vaswani et al., 2017), with **u**^R^(*t*) injected through AdaLN-Zero conditioning (Peebles and Xie, 2023). Attention pooling followed by an MLP predicts the MRF mean 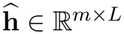 and element-wise log variance **ℓ** ∈ ℝ^*m×L*^.

The reader objective combines coefficient-wise mean squared error (MSE), Gaussian negative log-likelihood for the predicted uncertainty, and a target-energy-weighted correlation loss that preserves the temporal MRF shape:

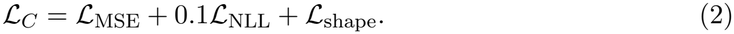

The individual loss terms are defined in Appendix C.

### 3.5. Stimulation-Conditioned Latent World Model

We adapt LeWorldModel (Maes et al., 2026) to learn stimulation-conditioned metabolite dynamics. Given the fitted concentration trajectory from an observed first session and a candidate second-session design **a**_2_, the model predicts the corresponding second-session latent trajectory without receiving an MRF as input (Figure 2B).

Let 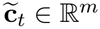 denote the normalised concentration trajectory and 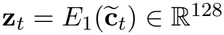 its latent representation. A second encoder conditions the prediction on the next stimulation state, the current and history *K*_*a*_ − 1 stimulation states, and the session-1 noise descriptor **n**_1_ ∈ ℝ^*m*^, where *K*_*a*_ = 20 is the stimulation-history length:

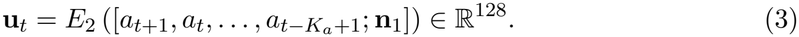

Given the observed states **z**_1:*T*_, a two-block, four-head causal Transformer autoregressively predicts the second-session trajectory:

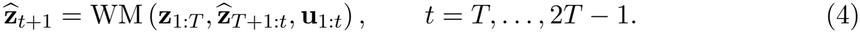

Stimulation and noise conditioning are injected through AdaLN-Zero (Peebles and Xie, 2023). During training, the context is encoded from noisy fitted concentrations, whereas the latent and concentration targets are constructed from the clean expected second-session trajectory. At deployment, only the first-session trajectory and candidate design **a**_2_ are needed.

Following joint-embedding predictive learning (Assran et al., 2023), ℒ_pred_ aligns the predicted and target latent trajectories. SIGReg prevents latent collapse (Balestriero and LeCun, 2025), while a decoder provides reconstruction and concentration-space prediction constraints through ℒ_dec_ and ℒ_obs_. The complete objective is

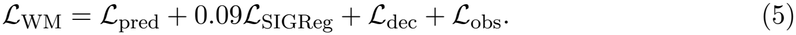

The individual loss definitions and implementation details are provided in Appendix D.

### 3.6. MRF-oriented Reward Learning

The reward heads predict MRF recovery error directly from the observed and imagined latent trajectories. As shown in Figure 2C, the *k*-th reward head receives 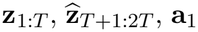, and **a**_2_, and predicts the scalar score *r̂*^(*k*)^. These predictions provide the surrogate scores used by CEM to rank candidate stimulation designs and select the optimised design 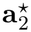.

During training, the full simulation and fitting pipeline produces the recovered second-session MRF 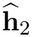. Its error relative to the ground-truth MRF **h** is measured using a two-component Kling–Gupta distance based on shape correlation *ρ* and variability ratio *α* (Gupta et al., 2009):

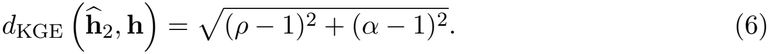

The reward target is the log expected distance over spectral-noise realisations ***ξ***:

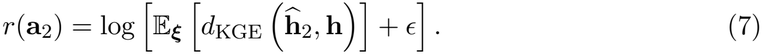

Lower values of *r* indicate better MRF recovery. Each *R*^(*k*)^ is a bidirectional two-block, four-head Transformer with width 128, followed by mean pooling and an MLP. Five independently initialised heads are trained to predict both the absolute target and the relative differences between candidates evaluated under the same context, following the deep-ensemble principle (Lakshminarayanan et al., 2017). Their mean prediction is used for candidate ranking. Further details are provided in Appendix E.

### 3.7. Stimulation Design with the Cross-Entropy Method

We use the cross-entropy method (CEM) to optimise one binary second-session design shared across subject groups (Rubinstein, 1999). As shown in Figure 2D, *i* indexes a candidate design 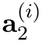, and *g* indexes one of the *G* subject groups. For group *g*, **z**_1:*T,g*_ denotes the latent trajectory encoded from the observed first session, and 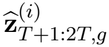 denotes the second-session trajectory imagined by the frozen world model under 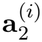. The *k*-th reward head, *R*^(*k*)^, scores the two trajectories together with the observed design **a**_1_ and candidate design 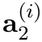. The final candidate score is averaged across the *K*_*R*_ = 5 reward heads and all *G* groups:

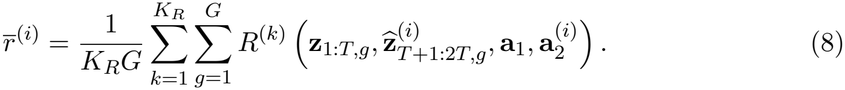

Here, 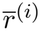 is the predicted log KGE distance of candidate *i*, and lower values indicate better predicted MRF recovery. CEM retains the lowest-scoring candidates and updates its proposal distribution towards these designs. The lowest-scoring sequence encountered is returned as 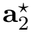. Search details are provided in Appendix F.

### 3.8. In-vivo Application

We apply the trained framework to the simultaneous visual fMRI–MRS data of Ip et al. (2017). The dataset contains 13 participants scanned at 7 T during alternating 64-s baseline and flickering-checkerboard blocks. Each functional run lasted 128 spectra (TR = 4 s) and was accompanied by a resting-state control condition. The spectra are processed and fitted using FSL-MRS (Clarke et al., 2021), with the shared-nuisance, time-varying concentration model described above and motivated by universal dynamic fitting (Clarke et al., 2024).

The observed run supplies the first-session context, from which the frozen world model and CEM recommend a hypothetical second-session sequence.

## 4. Results

### 4.1. Evaluation Setting

#### Simulation

Simulation used 64 held-out subjects at a noise level calibrated to an eight-subject average, with a median per-TR Glu SNR of 0.42. Three independent WM+CEM runs used disjoint training subjects. *Predicted* KGE was obtained from the frozen world model and reward heads, whereas *true* KGE was computed from simulated spectra using the MRF reader. Noise calibration and SNR calculation are described in Appendix G.

#### In vivo

The 13 participants were randomly partitioned three times into a five-subject context cohort and a complementary eight-subject held-out cohort. Designs were independently optimised from the eyes-open observations of both cohorts to assess reproducibility. Designs informed by the five-subject cohort were also evaluated on the held-out eyes-open cohort and compared with eyes-closed-informed and simulation-only designs.

### 4.2. The World Model Preserves Candidate-Design Ranking

Across even-block designs with different durations, randomised designs, and the WM+CEM designs, predicted and true Glu MRF-error reductions were strongly correlated (Spearman *ρ* = 0.95; Figure 3). The five-head ensemble correctly ranked WM+CEM above the even-block reference despite mildly optimistic absolute KGE predictions. Rollout examples and complete reward-head ablations are provided in Figure S3 and Table S3.

**Figure 3:**
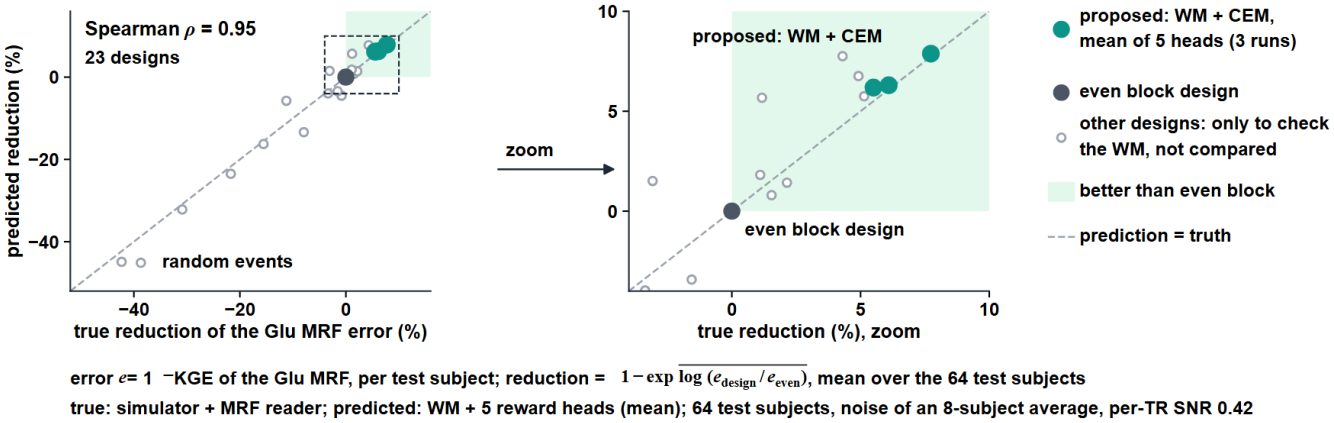
World-model design ranking. Predicted versus true reduction in Glu MRF error across even-block, randomised, and WM+CEM designs (Table S1); cyan points denote the three independent WM+CEM runs.

### 4.3. WM+CEM Improves Simulated MRF Recovery

Figure 4 compares the recovered Glu MRFs under the even-block, random-event, and WM+CEM designs. Across three independent runs, WM+CEM selected shorter, non-periodic schedules. Table 1 reports their aggregate performance relative to the even-block design: ΔKGE is the mean paired change in true KGE over the same 64 subjects, parentheses give the gap closed from the even-block design (0%) to the ideal-reader optimum (100%), Wins/64 counts subjects with higher true KGE, and *t*_pk_ is the time-to-peak error in seconds (Appendix E).

**Table 1:** Simulation performance of candidate stimulation designs.

|  | **KGE** |  |  |  |  |  |
|---|---|---|---|---|---|---|
| **Design** | **Predicted** | **True** | **Δ** | **Ideal** | **Wins/64** | ***t*<sub>pk</sub>** |
| Even block | 0.339 | 0.334 | – | 0.336 (0%) | – | 6.08 |
| Random events | 0.052 | 0.104 | −69% | 0.187 (−219%) | 5 | 6.76 |
| **WM+CEM (ours)** | **0.381** | **0.368** | +**10**% | **0.391 (80%)** | **41** | **5.96** |
| range across runs | 0.377–0.388 | 0.365–0.373 | 9–12% | 0.381–0.395 | 36–44 |  |
| Ideal-reader optimum | – | – | – | 0.405 (100%) | – | – |

**Figure 4:**
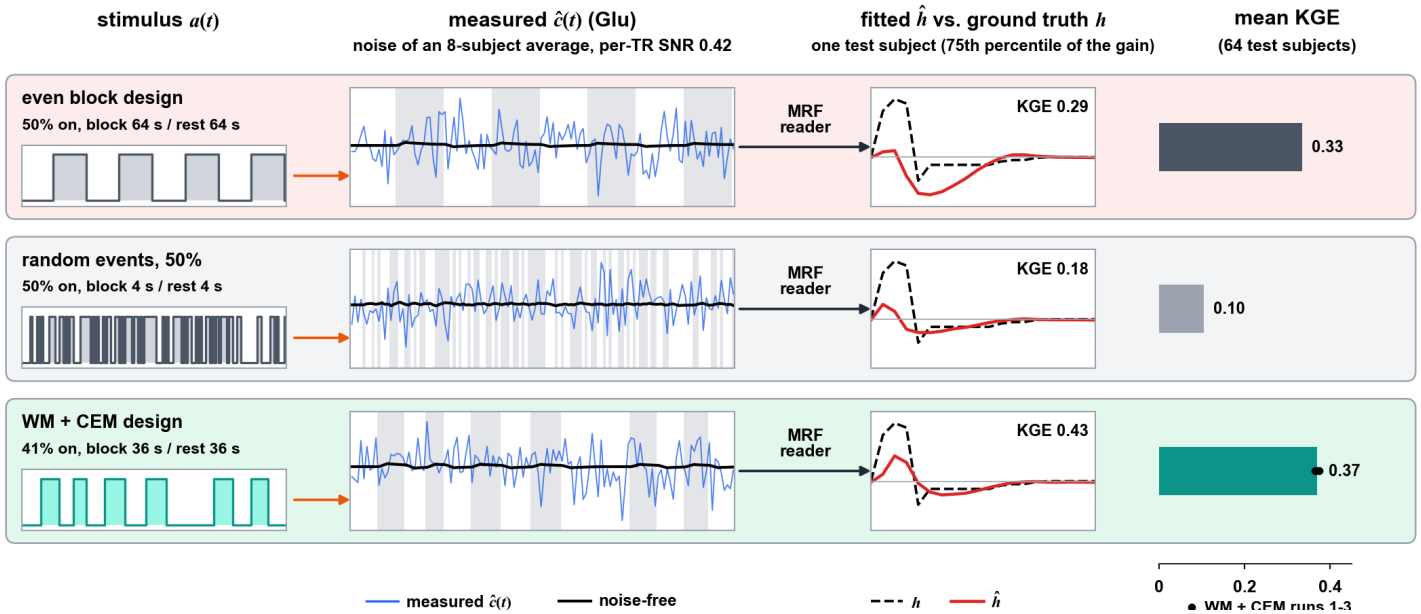
Simulated Glu MRF recovery for even-block, random-event, and WM+CEM designs. Black points denote the three independent WM+CEM runs.

WM+CEM increased mean true KGE from 0.334 to 0.368 (+10%, 95% bootstrap CI 4–16%; paired Wilcoxon signed-rank test, *p* = 0.003; each run *p* ≤ 0.017) and improved recovery in 41 of the 64 subjects, whereas random events degraded recovery. This gain is close to what the SNR allows: even for an oracle linear minimum mean-square-error (LMMSE) reader (Kailath et al., 2000) with the true MRF prior and noise level, the best design (the ideal-reader optimum) improved on the even block by only about 20%, and WM+CEM closed 80% of this gap. The improvement was concentrated in onset-transient rather than slow Glu responses (Table S2); complete design-level results and schedule parameters are reported in Table S1. In an out-of-distribution test, where one MRF family was held out from all training, WM+CEM still outperformed the even block (Appendix H.5).

### 4.4. In-Vivo Recommendations Are Reproducible and Condition-Dependent

Figure 5 compares designs independently optimised from the eyes-open first-session observations of the five- and eight-subject cohorts; agreement is the percentage of time points assigned the same stimulation state. Table 2 reports the predicted reduction in Glu MRF error when each candidate was evaluated on the held-out eyes-open cohort. The simulation-only design 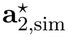, optimised without in-vivo observations, tests whether conditioning on the observed trajectory lowers the predicted Glu MRF error.

**Table 2:** Retrospective in-vivo evaluation of candidate session-2 designs.

| **Split** | **Cross-cohort**<br>**a**<sub>2</sub><sup>⋆</sup> agreement | **Predicted reduction in Glu MRF error on held-out eyes-open data (%)** |  |  |
|  |  | **Eyes-open context**<br>$(\widehat{\mathbf{c}}_1^{\mathrm{EO}}, \mathbf{a}_1) \rightarrow \mathbf{a}_2^{\star}$ | **Eyes-closed context**<br>$(\widehat{\mathbf{c}}_1^{\mathrm{EC}}, \mathbf{a}_1) \rightarrow \mathbf{a}_2^{\star}$ | **Simulation only**<br>**a**<sub>2,sim</sub><sup>⋆</sup> |
|---|---|---|---|---|
| 1 | 76% | 18% | 6% | 14% |
| 2 | 76% | 22% | 10% | 16% |
| 3 | 61% | 16% | 19% | 19% |

**Figure 5:**
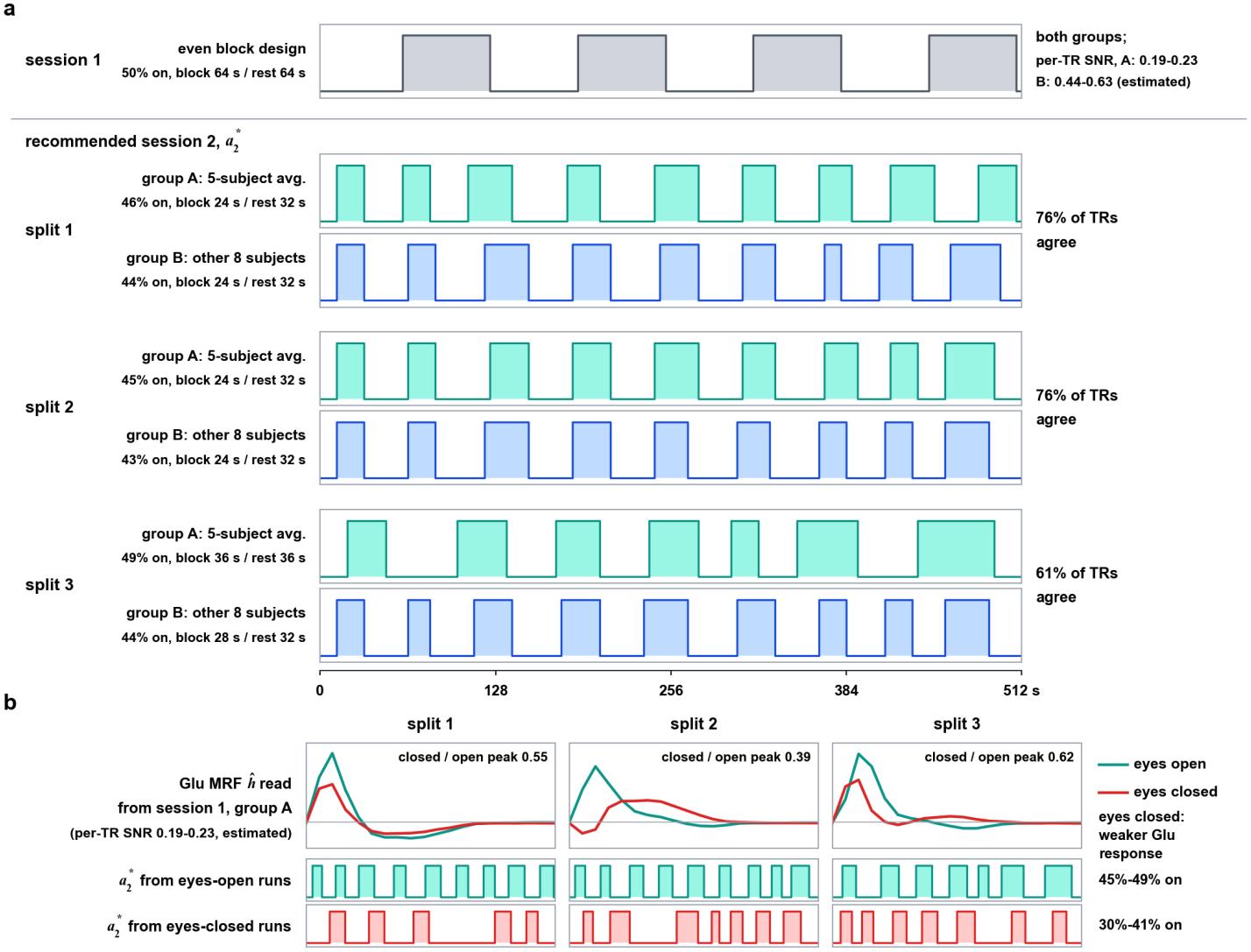
Retrospective in-vivo design analysis. **(a)** Cross-cohort reproducibility of 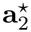. **(b)** Eyes-open- and eyes-closed-conditioned designs.

The independently optimised designs agreed on 61–76% of time points. Eyes-closed observations produced weaker Glu responses and different recommended designs (Figure 5b). Eyes-open conditioning generally outperformed the eyes-closed control (Table 2), indicating that the model used the observed metabolic response rather than collapsing to the stimulation sequence alone (Tables S4 and S5).

## 5. Discussion and Conclusion

This study is the first to frame fMRS stimulation design as model-based planning with a stimulation-conditioned world model. The learned dynamics and reward models preserved candidate ranking sufficiently for CEM to improve simulated MRF recovery, reaching 80% of the improvement attainable at this SNR. The optimised schedules lay between periodic blocks and random events, while improvements were concentrated in onset-transient responses, indicating that the optimal design may depend on the response phenotype. As an exploratory study, this work establishes the planning framework rather than a definitive schedule.

The in-vivo designs were partly reproducible across cohorts and generally distinguished eyes-open from eyes-closed contexts, although this distinction failed in one split. This cross-cohort agreement suggests that a design optimised once for a population, such as healthy controls, could be reused for new participants without a first session. Without fine-tuning, the simulation-trained world model matched an optimal linear predictor on held-out in-vivo data (Appendix H.3). The reported improvements remain model predictions until 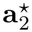 is prospectively acquired and compared with a conventional design, including in populations with different dynamics. Such data would also enable fine-tuning. The low SNR requires group averaging, which currently limits absolute recovery and participant-specific planning.

This study was limited to binary on/off actions and an MRF-recovery objective. Future work can plan richer actions and, because the world model is reward-agnostic, target other objectives, such as habituation or response-phenotype biomarkers, by retraining only the reward heads. The framework may also extend to fMRI with a BOLD observation model and an HRF- or task-specific objective.

## Acknowledgments

T.L. conceived the study, developed the methodology, performed the analyses, and wrote the manuscript. S.M.F. and W.T.C. jointly supervised this work and contributed equally as senior authors. S.J. provided supervisory guidance. Z.S. contributed through discussions with T.L. throughout the project. All authors reviewed and edited the manuscript. This research was funded in whole or in part by the Wellcome Trust (225924/Z/22/Z) and supported by the NIHR Oxford Health Biomedical Research Centre (NIHR203316). The views expressed are those of the author(s) and not necessarily those of the NIHR or the Department of Health and Social Care. The Centre for Integrative Neuroimaging was supported by core funding from the Wellcome Trust (203139/Z/16/Z and 203139/A/16/Z). We thank the UK BBSRC (grant number BB/W019582/1) for support. T.L. is financially supported by the China Scholarship Council and the University of Oxford (202408270020).

## Appendix A. Use of LLM Assistive Tools

The ideas of this work were conceived by the authors; no AI tools were used to generate the ideas. Large language models (LLMs) were used as assistive tools to edit the language of the text. AI coding assistants were used to help write the code; the authors checked the code and what it produced. The authors take full responsibility for the content of this paper.

**Figure S1:**
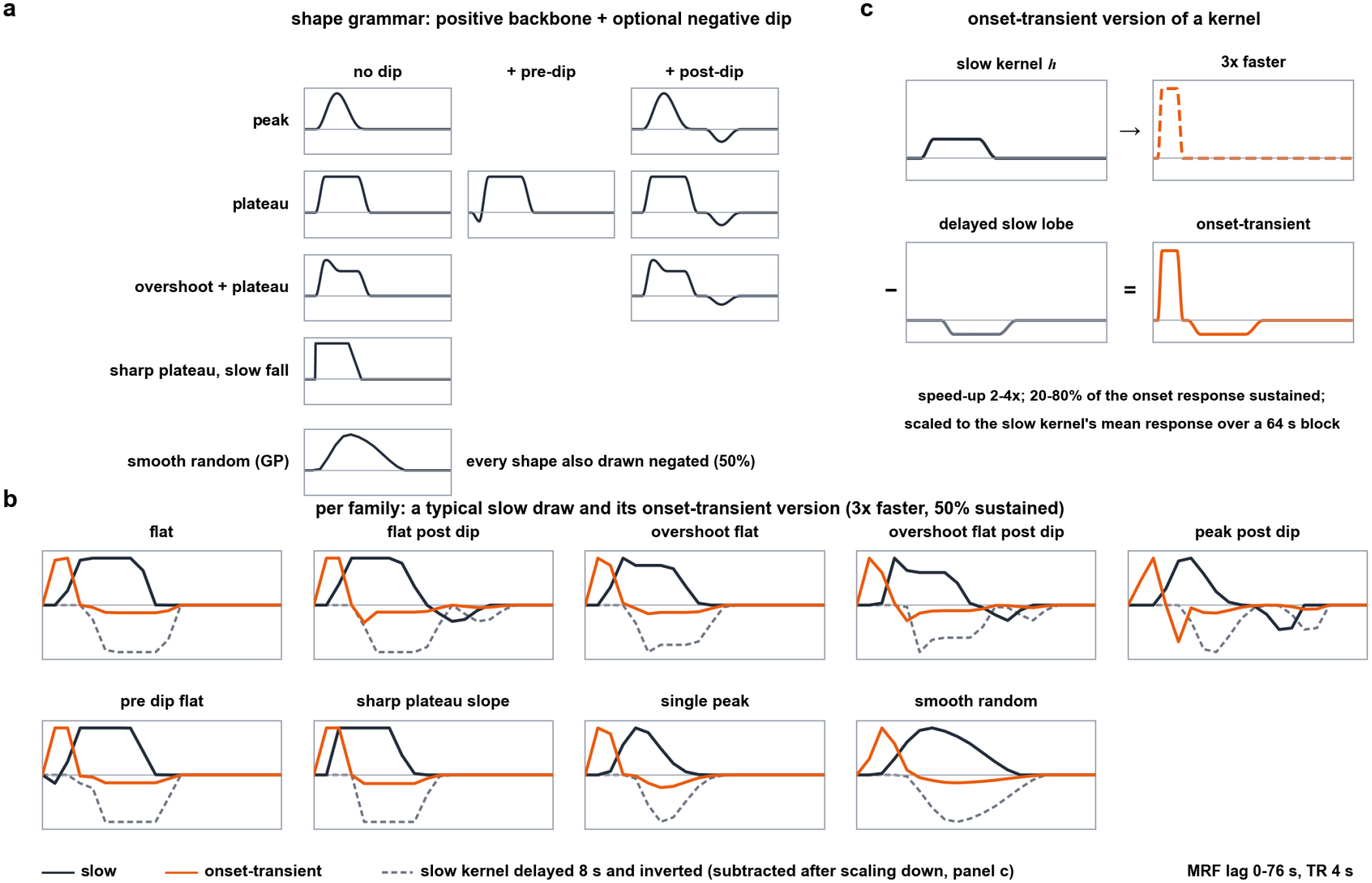
MRF families used in simulation. **(a)** Base families. **(b)** Slow and onset-transient pairs. **(c)** Onset-transient construction.

## Appendix B. Metabolic Response Simulation

### B.1. MRF Families

Each metabolite-specific MRF **h**_*j*_ ∈ ℝ^*L*^ contains *L* = 20 coefficients at TR = 4 s, covering response lags from 0 to 76 s. Base MRFs are sampled from peak, plateau, overshoot–plateau, sharp-plateau, and smooth-random families, with optional pre- or post-response dips and sign inversion (Figure S1a).

### B.2. Habituation, Recovery, and Saturation

Figure S2 summarises the simulation described in Section 3.2. During sustained stimulation, response sensitivity decreases and attenuates the effective stimulus; during rest, it recovers towards the fully recovered state. The effective stimulus is then convolved with the subject-specific MRF, after which saturation bounds the response before it is added to the baseline concentration.

**Figure S2:**
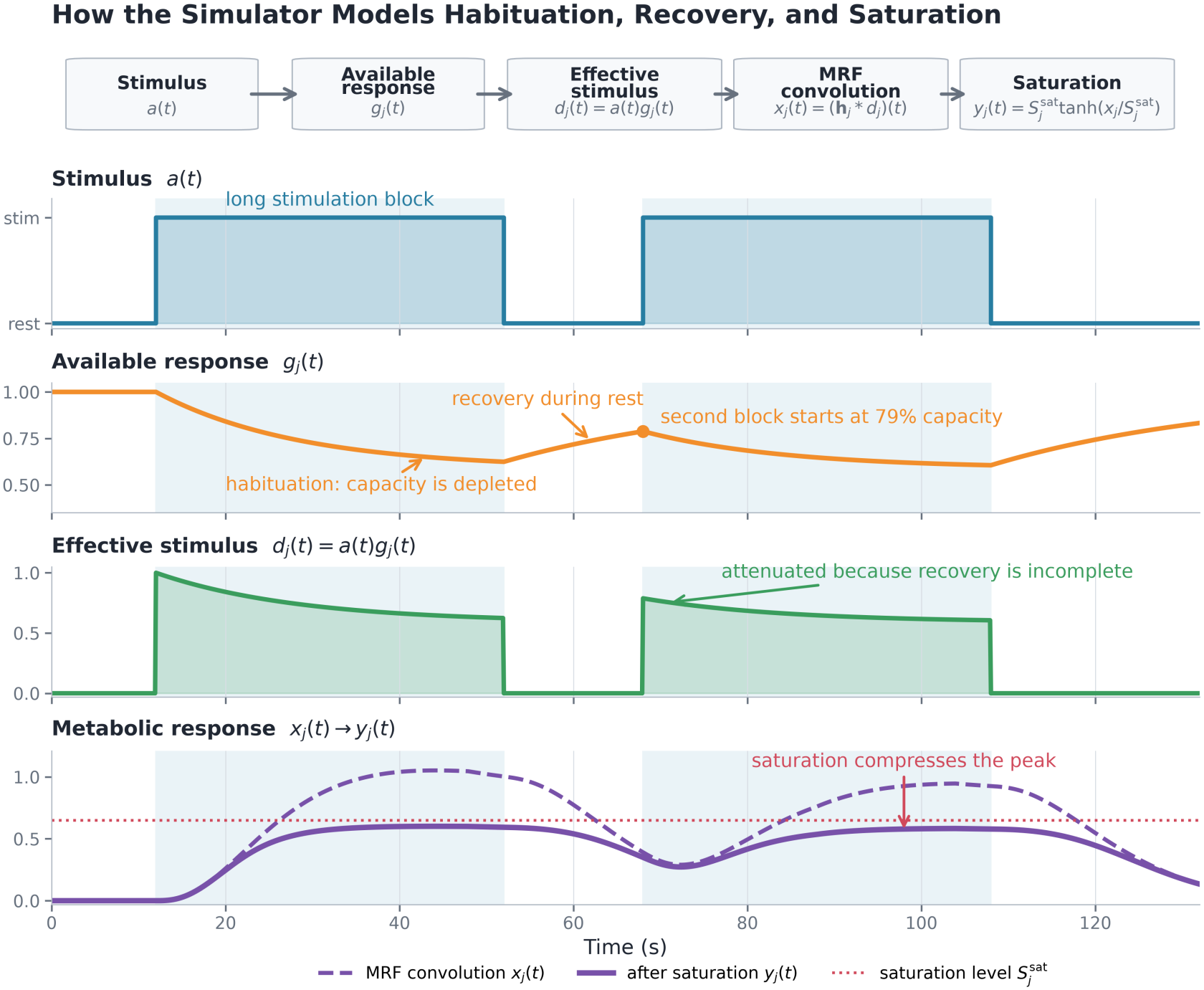
Simulation of habituation, recovery, and saturation.

### B.3. Onset-Transient MRFs

Each slow MRF is converted into an onset-transient counterpart by accelerating its initial response by a factor of two to four and retaining 20–80% of the onset response (Figure S1b). A delayed slow component is subtracted, and the result is scaled to match the slow MRF’s mean response over a 64-s block (Figure S1c).

## Appendix C. MRF Reader Losses

The MRF reader is supervised using the ground-truth MRF **h** and predicts its mean 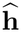 together with the element-wise log variance **ℓ**. The MSE term constrains coefficient-wise accuracy, the Gaussian negative log-likelihood trains the predicted uncertainty, and the correlation term preserves the temporal MRF shape. The latter is scaled by the target energy so that near-flat, low-amplitude MRFs do not contribute disproportionately.

The three terms in Equation 2 are

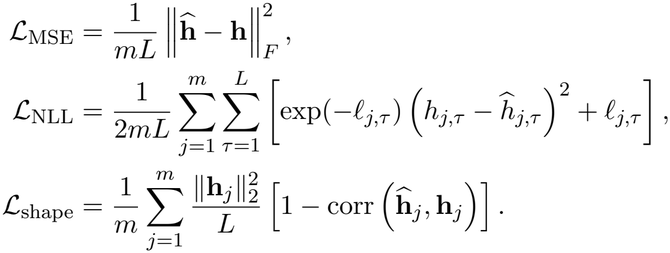

Here, *τ* indexes the *L* temporal coefficients of each metabolite-specific MRF, and corr(·, ·) denotes Pearson correlation across these coefficients.

## Appendix D. World-Model Training Details

Each metabolite is normalised using only the observed first-session trajectory: we subtract its session-1 temporal mean and divide by its maximum absolute deviation from that mean. The same session-1 normalisation parameters are applied to the second-session trajectory because no second-session observations are available when candidate designs are evaluated. The stimulation window in Equation (3) is zero-padded at the beginning of each session and does not extend across session boundaries. The descriptor **n**_1_ contains the metabolite-wise session-1 log noise-to-scale level averaged over TRs. Both *E*_1_ and *E*_2_ are linear–SiLU–linear networks.

The latent-prediction loss is

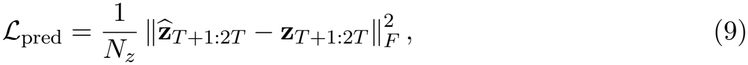

where *N*_*z*_ is the number of evaluated latent elements. A decoder *D*_*ψ*_ is trained from encoded states using stop-gradient:

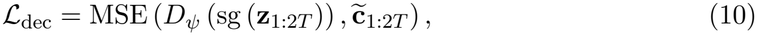

where sg denotes stop-gradient. The observation-space loss requires the predicted states to decode to the clean second-session trajectory:

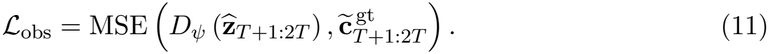

With sg blocking gradients to *E*_1_, ℒ_dec_ trains *D*_*ψ*_ to map encoded states back to concentrations, whereas ℒ_obs_ applies the same decoder to imagined states and constrains their concentration trajectories. The decoder is used only as an auxiliary concentration-space constraint during world-model training; reward heads score latent trajectories directly, so it is not used in CEM scoring.

SIGReg compares the empirical characteristic function of randomly projected embeddings with that of a standard Gaussian, following the characteristic-function normality test of Epps and Pulley (1983). For a batch of *B* embeddings 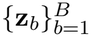 and unit random projection **v**_*q*_,

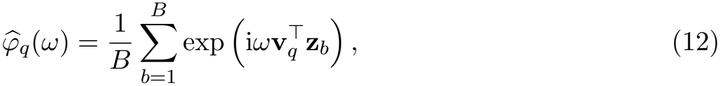

and

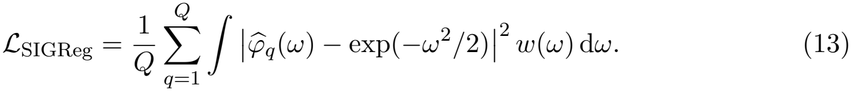

Here, *w*(*ω*) is the integration weight. The integral is approximated using 17 frequency knots and *Q* = 1024 random projections.

## Appendix E. Reward Target and Loss

The Kling–Gupta efficiency evaluates agreement using correlation, variability ratio, and mean ratio (Gupta et al., 2009). For the recovered MRF 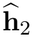 and ground-truth MRF **h**, the first two components are

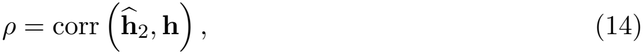

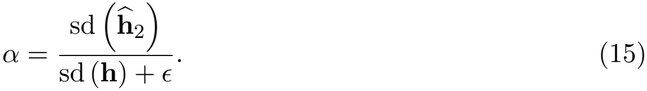

The conventional mean ratio is unstable for signed MRFs whose mean may be close to zero. We therefore omit this component and use the correlation and variability terms to obtain the two-component distance in Equation (6). We first used the squared recovery error as the reward target, but at fMRS SNR it favoured flattened MRF estimates with underestimated amplitude, a known property of squared-error criteria (Gupta et al., 2009); KGE scores shape (*ρ*) and amplitude (*α*) separately. We also report the time-to-peak error 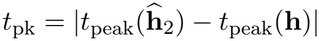, which was not used for training (Tables 1 and S1).

Different subject or group contexts can have different intrinsic MRF recovery difficulty, making their absolute reward levels not directly comparable. Because CEM ranks candidate designs within a fixed context, we remove the context-specific mean from both the targets and predictions. For context *b* containing *N*_*b*_ candidates,

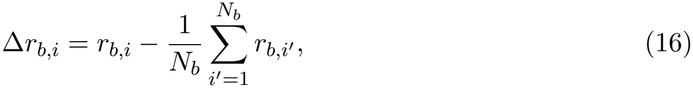

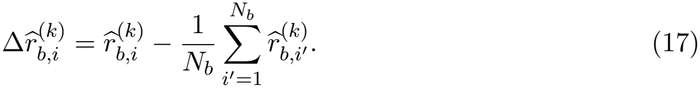

The resulting terms measure each candidate’s deviation from the mean of its context. The loss combines absolute reward prediction with these within-context differences:

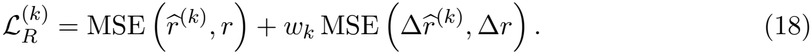

The five reward heads use (*w*_1_, *w*_2_, *w*_3_, *w*_4_, *w*_5_) = (1, 3, 10, 10, 30), giving them different emphasis on within-context candidate ranking.

**Appendix F. CEM Search Details**

At iteration *n*, the *i*-th candidate is sampled independently across time from

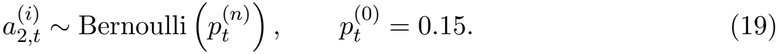

We sample 300 candidates, score them using Equation 8, and retain the indices of the 30 lowest-scoring candidates as the elite set E_*n*_. The proposal is updated using their mean:

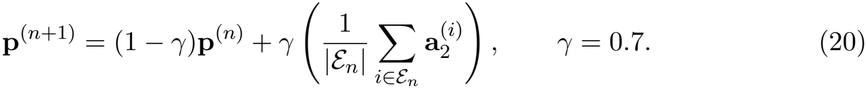

After 30 iterations, the lowest-scoring candidate encountered is returned as 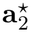.

## Appendix G. Noise Calibration and Per-TR Glu SNR

Simulation noise was calibrated using the eyes-closed runs, which contain no stimulus-locked response. Fitted Glu trajectories were converted to fractional change, linearly detrended, and pooled across subjects by inverse-variance weighting. We matched the temporal standard deviation of the simulated Glu noise to that of the pooled in-vivo trajectories. Because the simulation noise scale multiplies variance, it was adjusted using the squared ratio of the measured standard deviations. This yielded noise scales of 0.257, 0.157, and 0.097 for 5-, 8-, and 13-subject averages, respectively; simulation evaluation used the rounded eight-subject value of 0.16.

For simulated subject *i*, per-TR Glu SNR was defined as

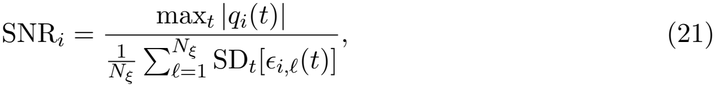

where *q*_*i*_(*t*) is the clean Glu log-concentration change under the even-block design and *ϵ*_*i*,ℓ_(*t*) is the temporally demeaned difference between noisy realisation ℓ and the clean trajectory. The median across the 64 held-out subjects was 0.423, reported as 0.42. This is a task-response SNR in fitted Glu concentration space rather than spectral SNR.

## Appendix H. Additional Quantitative Results

Figure S3 compares the true and imagined session-2 Glu trajectories for representative stimulation designs. The world model does not reproduce every noisy time-point fluctuation, but preserves the design-dependent trajectory differences required by the reward heads to rank candidate designs.

**Figure S3:**
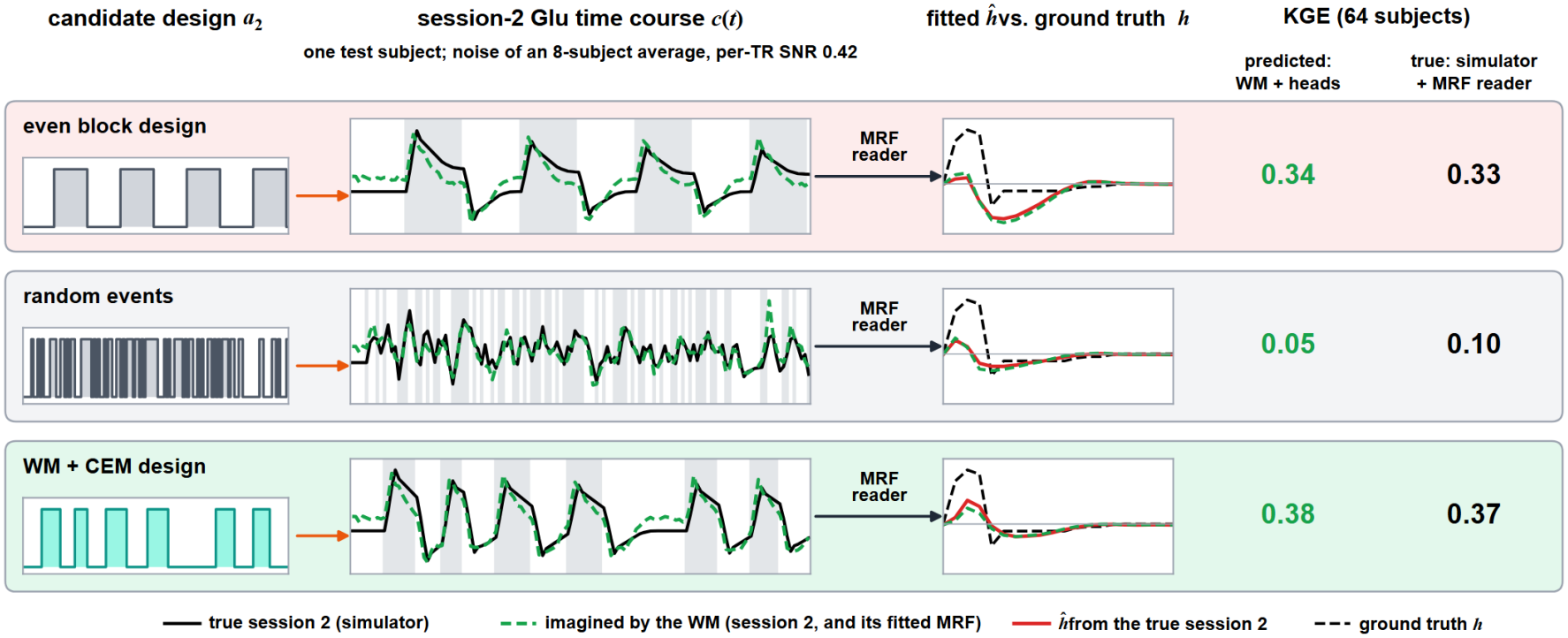
World-model rollout fidelity. True and imagined session-2 Glu trajectories, recovered MRFs, and predicted and true mean KGE for representative designs.

### H.1. Complete Simulation Results

Table S1 reports all 23 designs used to assess agreement between the world model and the full simulation pipeline. Stimulation denotes the percentage of session-2 time points assigned to stimulation. True and predicted reductions are changes in Glu MRF error relative to the even-block design. Ideal KGE is the ideal-reader KGE at noise levels calibrated to eight- and five-subject averages; *t*_pk_ is the time-to-peak error in seconds (Appendix E). Only WM+CEM is the proposed method; the remaining schedules serve as reference designs for testing design ranking.

The three WM+CEM runs consistently selected 41–44% stimulation with shorter blocks and rest periods than the even-block design. Across the three independent runs, true KGE ranged from 0.365 to 0.373. The reward model predicted the reduction in KGE distance relative to the even-block design within 2% of the value obtained from the full simulation pipeline. Several fixed blocks also improved on the even-block design, whereas short events performed poorly. The two closest to WM+CEM each had a weakness: 32/64 had a lower ideal KGE than every WM+CEM run at both noise levels, and 32/36 gained only a third as much as WM+CEM at the lowest noise level (Appendix H.4).

Table S2 separates subjects by simulated Glu response type. WM+CEM primarily improved recovery of onset-transient responses, for which long periodic blocks provided insufficient temporal information.

Among the 29 onset-transient responders, WM+CEM increased KGE by 0.095. Among the 35 slow responders, KGE decreased by 0.016. The aggregate gain therefore reflects improved recovery of transient response structure rather than a uniform improvement across all simulated MRFs.

Table S3 compares the five-head mean used by WM+CEM with a single reward head and an alternative ensemble score obtained by subtracting the across-head standard deviation from the mean. Rank agreement was calculated over all designs in Table S1. The remaining columns report the designs obtained when CEM used each reward-head configuration.

**Table S1:** Complete simulation results for all evaluated stimulation designs. True KGE is the mean over the 64 test subjects (SEM 0.030–0.044 for every design).

|  |  | **True** | **Wins** | **Reduction (%)** |  | **Ideal KGE** |  |  |
| **Design (on/off, s)** | **On** | **KGE** | **/64** | **True** | **Pred.** | **8 subj.** | **5 subj.** | ***t*<sub>pk</sub>** |
|---|---|---|---|---|---|---|---|---|
| *WM+CEM: five-head mean, three runs with disjoint training subjects* |  |  |  |  |  |  |  |  |
| **Run 1 (28/36)** | **42%** | **0.365** | **36** | **+6** | **+6** | **0.395** | **0.317** | **6.05** |
| **Run 2 (36/36)** | **41%** | **0.367** | **44** | **+6** | **+6** | **0.381** | **0.300** | **5.97** |
| **Run 3 (38/48)** | **44%** | **0.373** | **44** | **+8** | **+8** | **0.395** | **0.315** | **5.87** |
| *Even-block reference* |  |  |  |  |  |  |  |  |
| Even block (64/64) | 50% | 0.334 | – | 0 | 0 | 0.336 | 0.271 | 6.08 |
| *Additional reference designs* |  |  |  |  |  |  |  |  |
| 32/64 | 35% | 0.362 | 39 | +5 | +6 | 0.373 | 0.294 | 6.14 |
| 32/36 | 48% | 0.359 | 39 | +5 | +7 | 0.403 | 0.322 | 6.08 |
| 40/40 | 51% | 0.356 | 39 | +4 | +8 | 0.405 | 0.323 | 5.83 |
| 32/32 | 50% | 0.342 | 36 | +1 | +6 | 0.403 | 0.333 | 6.19 |
| 64/64 | 50% | 0.342 | 39 | +2 | +1 | 0.362 | 0.280 | 5.83 |
| 32/96 | 25% | 0.341 | 33 | +2 | +1 | 0.335 | 0.254 | 6.23 |
| 64/44 | 62% | 0.332 | 38 | +1 | +2 | 0.361 | 0.296 | 6.03 |
| 16/48 | 25% | 0.323 | 31 | −1 | −5 | 0.311 | 0.250 | 6.49 |
| 64/128 | 38% | 0.319 | 23 | −2 | −3 | 0.326 | 0.260 | 5.95 |
| 32/24 | 56% | 0.312 | 34 | −3 | +2 | 0.392 | 0.312 | 6.30 |
| 64/24 | 74% | 0.302 | 29 | −3 | −4 | 0.353 | 0.278 | 6.19 |
| 64/192 | 25% | 0.276 | 18 | −8 | −13 | 0.281 | 0.201 | 6.10 |
| 16/32 | 34% | 0.259 | 28 | −11 | −6 | 0.323 | 0.252 | 6.63 |
| 32/12 | 72% | 0.236 | 21 | −16 | −16 | 0.313 | 0.229 | 6.66 |
| 16/16 | 50% | 0.190 | 20 | −22 | −24 | 0.227 | 0.165 | 7.04 |
| 16/12 | 56% | 0.139 | 15 | −31 | −32 | 0.197 | 0.132 | 6.96 |
| Random events (4/4) | 50% | 0.104 | 5 | −39 | −45 | 0.187 | 0.112 | 6.76 |
| 16/8 | 66% | 0.079 | 5 | −42 | −45 | 0.174 | 0.111 | 7.00 |
| Jittered events (8/8) | 49% | 0.036 | 4 | −46 | −56 | 0.146 | 0.081 | 7.13 |
| Ideal-reader optimum | – | – | – | – | – | 0.405 | 0.317 | – |

**Table S2:** Glu MRF recovery by simulated response type.

| **Design** | **All** | **Slow** | **Onset-transient** |
|---|---|---|---|
| Even block | 0.334 | 0.383 | 0.275 |
| **WM+CEM** | **0.368** | **0.367** | **0.370** |

Averaging five independently initialised heads increased rank agreement from 0.89 to 0.95 and increased the mean true KGE of the resulting CEM designs from 0.363 to 0.368. Replacing the mean by the mean-minus-standard-deviation score did not improve the selected designs.

**Table S3:** Reward-head ensemble ablations.

| **Reward score** | **Spearman** *ρ* | **True KGE** | **Wins/64** | **Ideal KGE** |
|---|---|---|---|---|
| **Five-head mean** | **0.95** | **0.368 (0.365–0.373)** | **41 (36–44)** | **0.391** |
| Single head | 0.89 | 0.363 (0.348–0.374) | 41 (37–46) | 0.397 |
| Five-head mean − SD | 0.94 | 0.363 (0.359–0.367) | 41 (40–42) | 0.396 |

**Table S4:** In-vivo stimulation designs and cross-cohort agreement.

|  | **Eyes-open designs** |  |  | **Eyes-closed** | **Peak** $\widehat{\mathbf{h}}_1^{\mathrm{EC}}/\widehat{\mathbf{h}}_1^{\mathrm{EO}}$ |  |
| **Split** | **Five subj.** | **Eight subj.** | **TR agree.** | **five subj.** | **Five subj.** | **Eight subj.** |
|---|---|---|---|---|---|---|
| 1 | 46%, 24/32 | 44%, 24/32 | 76% (77%) | 30%, 32/54 | 0.55 | 0.19 |
| 2 | 45%, 24/32 | 43%, 24/32 | 76% (91%) | 41%, 28/28 | 0.39 | 0.10 |
| 3 | 49%, 36/36 | 44%, 28/32 | 61% (70%) | 39%, 28/40 | 0.62 | 0.12 |

### H.2. Detailed In-Vivo Results

Table S4 reports the designs optimised independently from the five- and eight-subject eyes-open cohorts. Here, EO and EC denote eyes-open and eyes-closed session-1 observations used to condition the optimisation, respectively, and one repetition time (TR) corresponds to 4 s. Each design entry reports the stimulation percentage followed by the median stimulation-block and rest durations in TRs. TR agreement is the percentage of acquisition time points assigned the same stimulation state by the two cohorts; it is averaged across all CEM restart pairs, with agreement for the displayed pair shown in parentheses. The final columns report the ratio between the peak Glu MRF amplitudes recovered from EC and EO session-1 observations.

The eyes-open cohorts consistently selected schedules with 43–49% stimulation, 24–36 s stimulation blocks, and 32–36 s rest periods. Cross-cohort agreement was highest in the first two splits. Eyes-closed observations produced different schedules and substantially smaller recovered Glu MRF peaks, confirming that the optimised design depends on the observed first-session trajectory.

Table S5 expands Table 2. In each split, every candidate design is scored on the held-out eight-subject eyes-open cohort by the reward ensemble, as the percentage reduction in predicted Glu MRF KGE distance relative to the even-block design (higher is better):

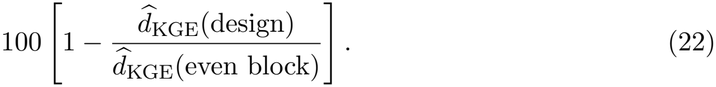

The columns differ only in the data used to choose the design. The transferred design, chosen from the other five subjects’ eyes-open runs, is the main test. The own-cohort design is chosen and scored on the same eight subjects, so it is an in-sample reference. The eyes-closed design is a negative control, and the last two designs use no in-vivo data.

In splits 1 and 2, the transferred design nearly matched the own-cohort design (18 vs. 19%; 22 vs. 22%) and clearly exceeded the eyes-closed control (6 and 10%) and both designs without in-vivo data; the spread across restarts was smaller than these differences. In split 3 it did not (16% vs. 19–23%). All values are model predictions, because the optimised designs have not been acquired.

**Table S5:** Predicted reduction in Glu MRF KGE distance relative to the even-block design.

|  | **Chosen from in-vivo session 1** |  |  | **No in-vivo data** |  |
| **Split** | **Transferred**<br>other 5, eyes open | **Own cohort**<br>same 8, eyes open | **Control**<br>other 5, eyes closed | **Simulation only** | **Fixed 32/32 s** |
|---|---|---|---|---|---|
| 1 | 18% (17–19%) | 19% (18–19%) | 6% (4–8%) | 14% | 16% |
| 2 | 22% (20–22%) | 22% (20–23%) | 10% (9–11%) | 16% | 18% |
| 3 | 16% (13–19%) | 23% (21–24%) | 19% (17–21%) | 19% | 22% |

*Higher is better. Parentheses: range over four CEM restarts.*

**Table S6:**
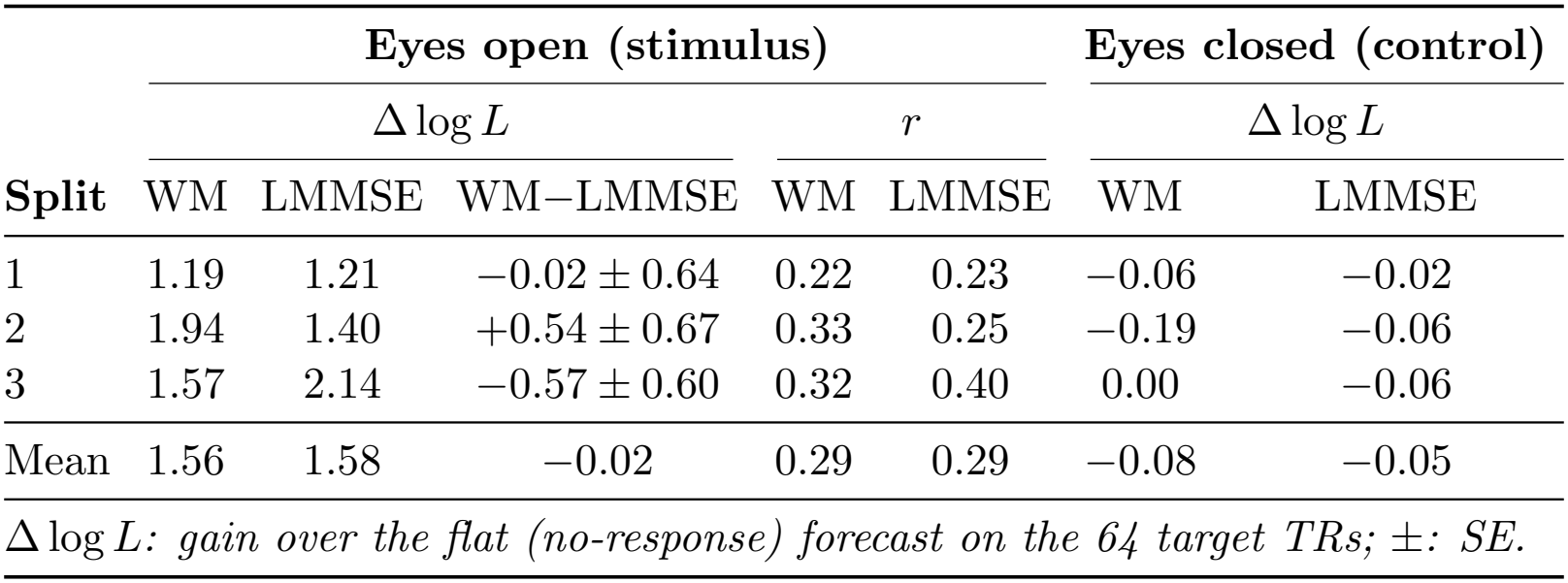
Forecasts of held-out in-vivo Glu trajectories by the simulation-trained world model without fine-tuning.

### H.3. Sim-to-Real Check

All models were trained only in simulation. To test transfer without fine-tuning, the world model received the first 64 TRs of each held-out eight-subject group average (Table S5) and predicted the remaining 64 TRs open-loop from this context alone. Eyes-closed runs served as a negative control. We compared it with a flat (no-response) forecast and an LMMSE forecast, the optimal linear predictor under the simulation MRF prior (Table 1), using the Gaussian log-likelihood gain over the flat forecast (Δ log *L*) and Pearson *r*.

The world model matched the LMMSE benchmark on eyes-open runs (mean Δ log *L* 1.56 vs. 1.58; *r* 0.29 vs. 0.29; within one SE in every split) and did not invent a response on eyes-closed runs (Table S6). We therefore did not fine-tune it. In addition, the available in-vivo runs contain only the even-block design, so fine-tuning on them risks biasing the model towards even-block data. Fine-tuning will be worthwhile once jittered in-vivo data are available, which we leave for future work.

**Table S7:** Change in simulated Glu MRF recovery (true KGE) relative to the even-block design across noise levels.

|  | **Noise scale** |  |  |  |  |
| **Design (on/rest, s)** | **0.16** | **0.097** | **0.05** | **0.02** | **0.01** |
|---|---|---|---|---|---|
| 32/32 | +0.046 | +0.024 | +0.012 | +0.031 | +0.006 |
| 32/36 | +0.034 | +0.034 | +0.027 | +0.037 | +0.007 |
| 40/40 | +0.043 | +0.031 | +0.033 | +0.015 | +0.009 |
| 32/64 | +0.020 | +0.041 | +0.026 | +0.026 | +0.020 |
| Linear optimum (12/16) | −0.045 | −0.027 | −0.012 | +0.025 | +0.010 |
| **WM+CEM (ours)** | +0.040 | +0.039 | +0.038 | +0.032 | +0.022 |

*WM+CEM: mean of three runs.*

### H.4. WM+CEM versus Fixed Blocks and Linear-Model Optimisation

The fixed blocks closest to WM+CEM in Table S1 appear competitive only in hindsight: they were selected post hoc against the true MRFs, which are unknown when an experiment is designed. Without ground truth, a classical alternative optimises the design under a linear response model (Dale, 1999; Liu et al., 2001), here by CEM with the ideal LMMSE reader. At the noise level of Table 1, this linear optimum was a near-periodic block (median 34 s on, 32 s off; ideal KGE 0.405), which the linear model could not separate from the 32/32, 32/36, and 40/40 blocks (0.403–0.405); their true KGE (0.342–0.359) was below that of every WM+CEM run (0.365–0.373). We re-scored these blocks, the 32/64 block, the linear optimum for the lowest noise level (median 12 s on, 16 s off), and WM+CEM at five noise levels, each with 64 new subjects and without re-optimisation (Table S7).

The best fixed block changed with the noise level, and each fell 0.013–0.026 KGE behind the best at some level, whereas WM+CEM stayed within 0.006 (mean of three runs) and was best at 0.05 and 0.01. At the lowest noise level, 32/32, 32/36, and 40/40 no longer improved significantly on the even block (+0.006 to +0.009, *p* ≥ 0.15, paired Wilcoxon signed-rank test), whereas WM+CEM gained +0.022; the low-noise linear optimum was worse than the even block at the eight-subject level (*p* = 0.007).

### H.5. Out-of-Distribution Simulated Subjects

We re-scored the even-block, random-event, and WM+CEM designs of Table 1 on four new sets of 64 simulated subjects at the eight-subject noise level, without retraining any model (Table S8). The first set was drawn from the training distribution as a reference. The other three departed from it: an MRF family (a dip before a delayed peak) excluded from training the MRF reader, world model, and reward heads; MRFs that varied faster or slower than in training (time scales of 2–4 or 20–40 s versus 6–14 s); and habituation and saturation always present at the strong end of their training ranges.

WM+CEM outperformed the even block for the MRF family not seen in training and under strong habituation and saturation (*p <* 0.001; each run *p* ≤ 0.004), and performed comparably for faster or slower MRFs (*p* = 0.61); random events degraded recovery in every set.

**Table S8:** Simulated Glu MRF recovery on test subjects within and outside the training distribution. WM+CEM: mean of three runs; ΔKGE and *p* (paired Wilcoxon signed-rank test) compare it with the even block.

|  | **True KGE** |  |  | **vs. even block** |  |
| **Test subjects** | **Even block** | **Random** | **WM+CEM** | **ΔKGE** | ***p*** |
|---|---|---|---|---|---|
| Training distribution | 0.380 | 0.123 | 0.401 | +0.021 | 0.011 |
| MRF family not in training | 0.061 | −0.297 | 0.102 | +0.041 | < 0.001 |
| Faster or slower MRFs | 0.319 | 0.014 | 0.322 | +0.002 | 0.61 |
| Strong habituation/saturation | 0.133 | −0.129 | 0.178 | +0.045 | < 0.001 |

## Notes

https://github.com/JasonLvernex/fMRS-WorldModel

### Competing Interest Statement

William T. Clarke has undertaken paid consultancy work for Voxel Systems Inc. in the broader field of Magnetic Resonance Spectroscopy. This consultancy was unrelated to the research presented in this manuscript.

## References

Dace Apšvalka, Andrew Gadie, Matthew Clemence, and Paul G. Mullins. Event-related dynamics of glutamate and BOLD effects measured using functional magnetic resonance spectroscopy (fMRS) at 3t in a repetition suppression paradigm. NeuroImage, 118:292–300, 2015. doi: 10.1016/j.neuroimage.2015.06.015.

Mahmoud Assran, Quentin Duval, Ishan Misra, Piotr Bojanowski, Pascal Vincent, Michael Rabbat, Yann LeCun, and Nicolas Ballas. Self-supervised learning from images with a joint-embedding predictive architecture. In Proceedings of the IEEE/CVF Conference on Computer Vision and Pattern Recognition, pages 15619–15629, 2023.

Randall Balestriero and Yann LeCun. LeJEPA: Provable and scalable self-supervised learning without the heuristics. arXiv preprint 2511.08544, 2025.

Marc A. Burock, Randy L. Buckner, Marty G. Woldorff, Bruce R. Rosen, and Anders M. Dale. Randomized event-related experimental designs allow for extremely rapid presentation rates using functional MRI. NeuroReport, 9(16):3735–3739, 1998. doi: 10.1097/00001756-199811160-00030.

Kurtland Chua, Roberto Calandra, Rowan McAllister, and Sergey Levine. Deep reinforcement learning in a handful of trials using probabilistic dynamics models. In Advances in Neural Information Processing Systems, volume 31, pages 4759–4770, 2018.

William T. Clarke, Charlotte J. Stagg, and Saad Jbabdi. FSL-MRS: An end-to-end spectroscopy analysis package. Magnetic Resonance in Medicine, 85(6):2950–2964, 2021. doi: 10.1002/mrm.28630.

William T. Clarke, Clémence Ligneul, Michiel Cottaar, I. Betina Ip, and Saad Jbabdi. Universal dynamic fitting of magnetic resonance spectroscopy. Magnetic Resonance in Medicine, 91(6):2229–2246, 2024. doi: 10.1002/mrm.30001.

Anders M. Dale. Optimal experimental design for event-related fMRI. Human Brain Mapping, 8(2–3):109–114, 1999. doi: 10.1002/(SICI)1097-0193(1999)8:2/3⟨109::AID-HBM7⟩3.0.CO;2-W.

Zijian Dong, Ruilin Li, Yilei Wu, Thuan Tinh Nguyen, Joanna Su Xian Chong, Fang Ji, Nathanael Ren Jie Tong, Christopher Li Hsian Chen, and Juan Helen Zhou. Brain-JEPA: Brain dynamics foundation model with gradient positioning and spatiotemporal masking. In Advances in Neural Information Processing Systems, volume 37, 2024. doi: 10.52202/079017-2732.

T. W. Epps and Lawrence B. Pulley. A test for normality based on the empirical characteristic function. Biometrika, 70(3):723–726, 1983. doi: 10.1093/biomet/70.3.723.

Gary H. Glover. Deconvolution of impulse response in event-related BOLD fMRI. NeuroImage, 9(4):416–429, 1999. doi: 10.1006/nimg.1998.0419.

Hoshin V. Gupta, Harald Kling, Koray K. Yilmaz, and Guillermo F. Martinez. Decomposition of the mean squared error and NSE performance criteria: Implications for improving hydrological modelling. Journal of Hydrology, 377(1–2):80–91, 2009. doi: 10.1016/j.jhydrol.2009.08.003.

Danijar Hafner, Timothy Lillicrap, Ian Fischer, Ruben Villegas, David Ha, Honglak Lee, and James Davidson. Learning latent dynamics for planning from pixels. In Proceedings of the 36th International Conference on Machine Learning, volume 97 of Proceedings of Machine Learning Research, pages 2555–2565. PMLR, 2019. URL https://proceedings.mlr.press/v97/hafner19a.html.

I. Betina Ip, Adam Berrington, Aaron T. Hess, Andrew J. Parker, Uzay E. Emir, and Holly Bridge. Combined fMRI–MRS acquires simultaneous glutamate and BOLD-fMRI signals in the human brain. NeuroImage, 155:113–119, 2017. doi: 10.1016/j.neuroimage.2017.04.030.

Thomas Kailath, Ali H. Sayed, and Babak Hassibi. Linear Estimation. Prentice Hall, Upper Saddle River, NJ, 2000. ISBN 9780130224644.

Renée S. Koolschijn, William T. Clarke, I. Betina Ip, Uzay E. Emir, and Helen C. Barron. Event-related functional magnetic resonance spectroscopy. NeuroImage, 276:120194, 2023. doi: 10.1016/j.neuroimage.2023.120194.

T. Kuwabara, H. Watanabe, K. Tanaka, S. Tsuji, M. Ohkubo, T. Ito, K. Sakai, and T. Yuasa. Mitochondrial encephalomyopathy: Elevated visual cortex lactate unresponsive to photic stimulation – a localized 1H-MRS study. Neurology, 44(3):557, 1994. doi: 10.1212/WNL.44.3_Part_1.557.

Balaji Lakshminarayanan, Alexander Pritzel, and Charles Blundell. Simple and scalable predictive uncertainty estimation using deep ensembles. In Advances in Neural Information Processing Systems, volume 30, pages 6402–6413, 2017.

Martin A. Lindquist, Ji Meng Loh, Lauren Y. Atlas, and Tor D. Wager. Modeling the hemodynamic response function in fMRI: Efficiency, bias and mis-modeling. NeuroImage, 45(1):S187–S198, 2009. doi: 10.1016/j.neuroimage.2008.10.065. fMRS World Model

Thomas T. Liu and Lawrence R. Frank. Efficiency, power, and entropy in event-related fMRI with multiple trial types. part i: Theory. NeuroImage, 21(1):387–400, 2004. doi: 10.1016/j.neuroimage.2003.09.030.

Thomas T. Liu, Lawrence R. Frank, Eric C. Wong, and Richard B. Buxton. Detection power, estimation efficiency, and predictability in event-related fMRI. NeuroImage, 13 (4):759–773, 2001. doi: 10.1006/nimg.2000.0728.

Romy Lorenz, Ricardo Pio Monti, Inês R. Violante, Christoforos Anagnostopoulos, Aldo A. Faisal, Giovanni Montana, and Robert Leech. The automatic neuroscientist: A framework for optimizing experimental design with closed-loop real-time fMRI. NeuroImage, 129: 320–334, 2016. doi: 10.1016/j.neuroimage.2016.01.032.

R. J. Maddock, M. H. Buonocore, A. R. Miller, J. H. Yoon, S. K. Soosman, and A. M. Unruh. Abnormal activity-dependent brain lactate and glutamate+glutamine responses in panic disorder. Biological Psychiatry, 73(11):1111–1119, 2013. doi: 10.1016/j.biopsych.2012.12.015.

Lucas Maes, Quentin Le Lidec, Damien Scieur, Yann LeCun, and Randall Balestriero. LeWorldModel: Stable end-to-end joint-embedding predictive architecture from pixels. arXiv preprint 2603.19312, 2026.

Paul G. Mullins. Towards a theory of functional magnetic resonance spectroscopy (fMRS): A meta-analysis and discussion of using MRS to measure changes in neurotransmitters in real time. Scandinavian Journal of Psychology, 59(1):91–103, 2018. doi: 10.1111/sjop.12411.

William Peebles and Saining Xie. Scalable diffusion models with transformers. In Proceedings of the IEEE/CVF International Conference on Computer Vision, pages 4195–4205, 2023.

Reuven Y. Rubinstein. The cross-entropy method for combinatorial and continuous optimization. Methodology and Computing in Applied Probability, 1:127–190, 1999. doi: 10.1023/A:1010091220143.

Jeffrey A. Stanley and Naftali Raz. Functional magnetic resonance spectroscopy: The “new” MRS for cognitive neuroscience and psychiatry research. Frontiers in Psychiatry, 9:76, 2018. doi: 10.3389/fpsyt.2018.00076.

Ashish Vaswani, Noam Shazeer, Niki Parmar, Jakob Uszkoreit, Llion Jones, Aidan N. Gomez, Łukasz Kaiser, and Illia Polosukhin. Attention is all you need. In Advances in Neural Information Processing Systems, volume 30, 2017.

